# ProtFunc: A Shared Sequence–Structure Backbone for Joint and Task-Specialized Protein Function Prediction

**DOI:** 10.64898/2026.12.02.770713

**Authors:** Timothy Voss, Tyra Stickel, Dustin Eisenhardt, Florian Buettner, Giuseppe Serra

## Abstract

Protein function arises at several scales: catalytic residues drive enzymatic reactions, binding pockets determine which ligands a protein recognizes, and together they define its overall activity. Computational methods, however, largely treat these levels as separate problems, with dedicated tools for active- and binding-site detection, ligand identification, and Enzyme Commission (EC) classification. Answering a single functional question therefore requires chaining several models, each trained and evaluated in isolation. This is most limiting for ligand prediction, where classifiers are usually evaluated on known pockets, even though, in practice, the pocket must first be found. We introduce ProtFunc, a unified sequence–structure model that predicts active-site residues, binding-site residues, ligand classes, and third-level EC (EC3) classes from a shared protein representation. Predicted active- and binding-site states feed directly into the enzyme and ligand classifiers, so no annotated sites are needed at inference. Compared with specialists retrained on the same data split, ProtFunc reaches F1 scores of 0.870 for active sites (approximately 0.1% higher than MERA), 0.730 for binding sites (1.3% higher than CLAPE-SMB and 1.2% lower than MPBind), and 0.831 for EC3 (1.4% higher than CLEAN). Site specialists achieve higher average precision. In end-to-end ligand prediction across 29 classes, where pockets must first be located, ProtFunc reaches a micro-F1 of 0.739 versus 0.602 for the MPBind–ErePOC cascade, an approximately 23% relative improvement under the same pocket-matching and error-counting rules. These results show that ProtFunc can provide all four functional outputs in a single model while improving end-to-end ligand prediction over the evaluated cascade of specialized models. By connecting site localization directly with functional classification, ProtFunc integrates prediction across residue, pocket, and protein scales without requiring annotated sites at inference.

## 1 Introduction

Understanding protein function requires looking at different scales at once. Individual catalytic residues carry out chemical reactions, binding residues group into pockets to accommodate particular ligands, and the whole protein carries enzymatic activity. Predicting function at each of these levels supports applications ranging from enzyme engineering to drug discovery. We consider four prediction tasks that follow these scales: identifying active-site residues, locating ligand-binding residues, assigning ligand classes to pockets, and predicting enzymatic activity at the third level of the EC hierarchy (EC3).

Each of these tasks has dedicated specialist methods. At the residue level, MERA [1] predicts active sites, while CLAPE-SMB [2], MPBind [3], and AF2BIND [4] identify ligand-binding residues. At the pocket level, ErePOC [5] and DrugCLIP [6] model relationships between pockets and ligands. At the protein level, CLEAN [7] learns representations for enzyme classification. These methods address individual tasks or selected groups of related tasks. Obtaining all four functional outputs therefore requires combining separate models.

This separation creates three problems. First, answering a functional question that spans scales requires chaining separate models, which means deciding how the predictions of one become the inputs of another. In such cascades, localization errors propagate into classification. Second, many classifiers assume inputs that are unavailable for uncharacterized proteins. Pocket-based methods such as ErePOC and DrugCLIP take a specified binding pocket as input, supplied through structural annotation or a separate pocket-detection method [5, 6]. DrugCLIP additionally uses three-dimensional representations of candidate molecules for pocket–molecule scoring [6]. Third, the tasks share biological information: enzyme active sites connect substrate binding with the catalytic residues that participate in the reaction mechanism [8]. This relationship motivates examining whether a shared representation can support site localization and functional classification. Models trained separately cannot exploit these dependencies.

In this work, we ask whether a single model can predict all four outputs and investigate where task specialization still helps. To this end, we introduce ProtFunc, which encodes protein sequence and structure in a shared backbone. Predicted active- and binding-site states are passed directly to the enzyme and ligand readouts, so functional classification proceeds without annotated sites at inference. The ligand readout assigns one or more labels from a vocabulary of 29 ligand classes using only protein-side information, without a ligand structure or candidate-ligand representation as input. We compare ProtFunc with specialist methods trained on the same data, and we evaluate ligand prediction both on annotated pockets and end-to-end (i.e., where pockets must first be located). ProtFunc achieves an active-site F1 of 0.870, compared with 0.869 for MERA. Its binding-site F1 of 0.730 lies between CLAPE-SMB (0.721) and MPBind (0.739). For EC3, ProtFunc reaches a micro-F1 of 0.831, compared with 0.820 for CLEAN. MERA, CLAPE-SMB, and MPBind achieve higher average precision for residue localization, whereas CLEAN achieves higher Hits@1 for EC3 classification. In the end-to-end case, ProtFunc outperforms a cascade of MPBind and ErePOC evaluated under identical conditions. Loss ablations reveal that a model trained only for ligand prediction classifies annotated pockets more accurately than ProtFunc, yet reaches an end-to-end micro-F1 of only 0.512, compared with 0.739 for the full model. Better pocket classification can therefore coexist with worse ligand prediction once the models must also find the pockets.

Our contributions can be summarized as follows:

1. We introduce ProtFunc, a unified sequence–structure model that predicts active sites, binding sites, ligand classes, and EC3 classes, using predicted site states so that no annotated sites are needed at inference.
2. We show that ProtFunc reaches F1 close to specialist methods retrained on the same data, and outperforms a detector–classifier cascade in end-to-end ligand prediction.
3. We analyze task specialization through loss ablations, showing that the benefits of task specialization are task-dependent, and that better classification of annotated pockets can coexist with worse end-to-end prediction.

## 2 Related work

### 2.1 Binding-Site Prediction

Binding-site prediction identifies residues through which proteins interact with ligands, providing the local context needed to study molecular recognition. Methods can draw on amino-acid sequences, pretrained representations, and three-dimensional structures. ESM-2 is a pretrained protein language model that generates contextual residue embeddings from protein sequences [9]. Structural information can be obtained from experimental coordinates or prediction methods such as AlphaFold2, whose models are also distributed through the AlphaFold Protein Structure Database [10, 11].

Several binding-site predictors exploit these information sources in different ways. CLAPE-SMB uses pretrained protein language-model features and contrastive learning to predict small-molecule binding residues [2]. MPBind combines language-model embeddings with structural features and an equivariant graph neural network, jointly predicting binding residues for several categories of interaction partners [3]. AF2BIND uses pair representations extracted from AlphaFold2 as inputs to a residue-level classifier [4]. These methods provide complementary sequence-based and structure-informed approaches to localization. ProtFunc combines sequence embeddings and structural features within a shared residue graph, whose states support residue, pocket, and protein readouts.

### 2.2 From Active-Site to Enzyme Function

Identifying catalytic residues helps connect a protein’s sequence and structure to the chemical reaction it performs. Active-site predictors address this localization problem directly. MERA combines multimodal features, mixture-of-experts modeling, and retrieval augmentation to identify active sites at residue level [1].

Enzyme classification assigns reaction labels to the whole protein. CLEAN learns contrastive protein representations for EC annotation [7], while HIT-EC uses a hierarchical transformer architecture to capture sequence information and dependencies between EC levels [12]. Structural approaches can instead focus on the local environment associated with enzyme activity. TopEC uses a localized three-dimensional descriptor and graph neural networks to predict EC classes from enzyme structures [13].

Localization can also inform enzyme classification through an explicit computational connection. GraphEC combines protein language-model features with geometric graph learning on predicted structures. Its active-site predictor assigns residue scores that guide attention and pooling for EC classification [14]. GraphEC therefore provides a direct precedent for using predicted catalytic-site information in enzyme annotation. ProtFunc also connects site prediction with functional classification and extends this approach to binding-site states and pocket-level ligand labels.

### 2.3 From Pockets to Ligand Classes

Ligand prediction complements enzyme annotation by characterizing the molecules a protein can recognize. Pocket-based methods represent the local binding environment to distinguish ligand preferences or retrieve compatible molecules. DrugCLIP learns a shared representation space using separate three-dimensional encoders for protein pockets and candidate molecules. It ranks molecules by their similarity to a supplied pocket representation, formulating virtual screening as a retrieval task [6].

ErePOC learns function-aware pocket representations from ESM-2 residue embeddings. It averages embeddings over a specified set of pocket residues and projects the resulting vector into a learned latent space. During training, similarities between ligand fingerprints supervise the relationships between pocket representations, encouraging pockets associated with chemically similar ligands to receive similar embeddings [5]. Its pocket encoder can subsequently generate representations without a candidate ligand as input. Both approaches require a pocket definition before representation or scoring. This definition can come from structural annotations or a separate pocket-detection method. Thus, their application to uncharacterized proteins involves a localization step whose errors can affect subsequent ligand predictions.

ProtFunc brings active-site localization, binding-site localization, EC3 prediction, and pocket-level ligand classification into one jointly trained sequence–structure model. Predicted site states feed the functional readouts, allowing both enzyme and ligand predictions to use the localization information learned within the shared architecture.

## 3 Methodology

ProtFunc predicts active-site residues, binding-site residues, EC3 classes, and pocket-level ligand classes from a single shared encoder (Figure 1). We first formalize the four tasks and the two settings in which ligand prediction can be evaluated (Section 3.1). We then describe the shared sequence–structure encoder (Section 3.2), the residue-level site readouts (Section 3.3), and how predicted site states are passed to the enzyme and ligand readouts (Section 3.4). Implementation details are reported in Appendix A.

**Figure 1.**
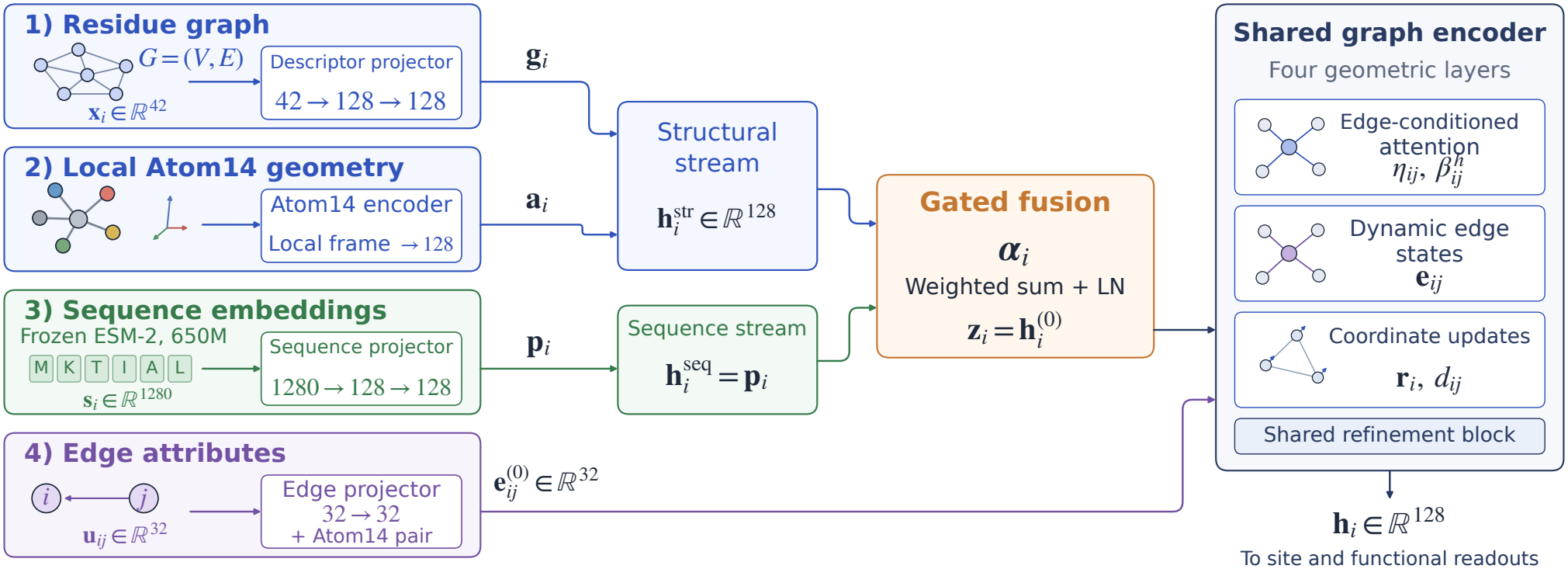
ProtFunc sequence–structure backbone. ProtGraph residue features and local Atom14 geometry form the structural stream; projected ESM-2 embeddings form the sequence stream. Gated fusion supplies the shared four-layer geometric graph transformer. Edge encodings condition attention, dynamic edge states and coordinate updates.

### 3.1 Problem Setup and Notation

We construct residue graphs using ProtGraph, our pipeline for aligning protein structures, sequence embeddings, and residue annotations. Each protein is represented as a graph *G* = (*V, E*), where each node *i* ∈ *V* corresponds to one residue and edges connect residues that are adjacent in the chain or interact in three dimensions. At the residue level, we predict whether residue *i* belongs to an active site (task A), 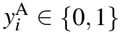, and whether it binds a ligand (task B), 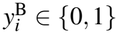 At the protein level, we predict the set of EC3 classes (task EC), *Y*^EC^ ⊆ 𝒴^EC^, with |𝒴^EC^| = 104. At the pocket level, a pocket *P*⊆ *V* is a connected set of residues within a binding region (Section 3.3), and we predict its ligand classes (task L), *Y*^L^(*P*) ⊆ 𝒴^L^, with |𝒴^L^| = 29 ChEBI classes. Protein- and pocket-level tasks are multi-label.

To construct predicted pockets, we first select every residue with a predicted binding-region probability at or above a pocket threshold, i.e., 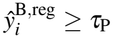, where *τ*_P_ is selected on the validation set (see Appendix A). We then take the subgraph of *G* induced by the selected residues, retaining all edges that connect two selected residues, and compute its connected components. Each component with at least three residues defines a predicted pocket 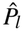. Smaller components are discarded. A protein therefore yields no predicted pocket when no residue reaches *τ*_P_, or when every resulting component has fewer than three residues; the ligand labels of its annotated pockets then count as false negatives in the end-to-end evaluation.

Ligand prediction can be evaluated in two settings. In the *oracle* setting, the annotated pockets {*P*_*k*_} of a protein are given, and only their ligand classes must be predicted. In the *end-to-end* setting, the model receives only the protein and must first predict pockets 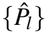 from its own binding-region predictions, as described above. Predicted and annotated pockets are matched one-to-one by maximizing their total intersection over union, excluding pairs without overlap. Ligand labels of unmatched annotated pockets count as false negatives, and labels predicted on unmatched predicted pockets count as false positives. Pocket–ligand methods such as ErePOC and DrugCLIP require a given pocket and therefore address the oracle setting [5, 6], while ProtFunc addresses both.

### 3.2 Shared Sequence–Structure Encoder

The encoder combines four inputs: residue descriptors, local heavy-atom geometry, sequence embeddings, and edge attributes (Figure 1). We describe these inputs in turn, followed by the graph layers that combine information across residues.

#### 3.2.1 Residue descriptors

Each residue *i* has a descriptor **x**_*i*_ ∈ ℝ^42^ containing amino-acid identity, physicochemical properties, secondary structure, solvent accessibility, and torsion-angle encodings. The physicochemical features include seven Meiler descriptors [15] and three ExPASy-derived properties [16]. A 42 *→* 128 *→* 128 multilayer perceptron (MLP) produces the descriptor representation **g**_*i*_ ∈ ℝ^128^. The complete feature list is given in Appendix A.

#### 3.2.2 Local heavy-atom geometry

The Atom14 representation stores coordinates for up to fourteen heavy atoms per residue, with a mask identifying available atoms [10]. A residue-local encoder captures their spatial arrangement. Atom positions are expressed in a local coordinate frame defined by the backbone atoms N, C*α*, and C. A transformer processes the atoms within each residue, and masked mean and maximum pooling summarize its outputs into **a**_*i*_ ∈ ℝ^128^.

A learned gate controls the residual contribution of **a**_*i*_ to **g**_*i*_, producing the structural representation 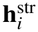. The residual’s final projection is initialized to zero, allowing the model to learn its contribution during training. A separate Atom14 path describes relationships between connected residues and is introduced below with the edge attributes.

#### 3.2.3 Sequence embeddings and gated fusion

The frozen ESM-2 protein language model supplies a contextual embedding **s**_*i*_ ∈ ℝ^1280^ for each residue [9]. A 1280 *→* 128 *→* 128 MLP maps it to the sequence representation 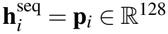.

A feature-wise gate combines the sequence and structural representations:

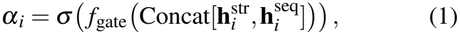

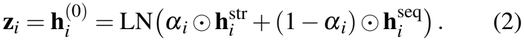

Here, Concat concatenates feature vectors, *f*_gate_ is a trainable MLP, *σ* is the element-wise sigmoid function, *⊙* denotes element-wise multiplication, and LN denotes layer normalization. Each entry of *α*_*i*_ ∈ [0, 1]^128^ controls the relative contribution of the two streams to one feature channel.

#### 3.2.4 Edge attributes and pairwise heavy-atom geometry

Edges connect residues through peptide bonds, spatial contacts, hydrogen bonds, disulfide bonds, or ionic interactions. Each directed edge from residue *j* to residue *i* has an attribute vector **u**_*ij*_∈ ℝ^32^ describing interaction types, inter-residue distances, sequence separation, and side-chain orientation. An MLP projects these attributes to 32 channels.

The pairwise Atom14 encoder captures heavy-atom distances and contacts between connected residues. Thus, the two Atom14 encoders describe complementary geometric information: the arrangement of atoms within a residue and the relationships between atoms of neighboring residues. The pair encoder maps a 44-dimensional geometric descriptor through a 44 *→* 64 *→* 32 MLP. Its output is added to the projected edge attributes, giving 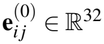. The final projection of this correction is initialized to zero. Both Atom14 paths use the input heavy-atom coordinates throughout the forward pass.

#### 3.2.5 Geometric graph-transformer layers

Four successive geometric graph-transformer layers propagate information between connected residues. Each layer contains edge-conditioned multi-head attention [17], a gated message residual, a feed-forward update, an edge update, and a coordinate update.

At layer *ℓ* ∈ {0, 1, 2, 3}, the layer receives residue representations 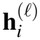 edge representations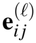, and separate coordinate vectors 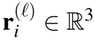. These coordinates are initialized from the input C*α* positions and determine the current inter-residue distances:

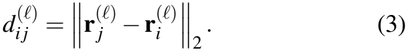

Each scalar distance is expanded into sixteen Gaussian basis values,

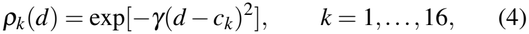

where the fixed centers *c*_*k*_ are evenly spaced between 0 and 20 Å, and *γ* controls their width based on the spacing between adjacent centers. Together, these values form *ρ*(*d*) ∈ ℝ^16^. The edge geometry input is

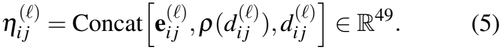

For each of four attention heads, this vector contributes an additive attention bias and an edge-dependent term to the message, giving attention weights 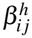 (Appendix A).

The coordinate update uses attention weights and learned scalar coefficients to combine relative displacement vectors between neighboring residues, following the relative-vector construction of E(n)-equivariant graph networks [18]. The resulting increment is capped at a norm of 1 Å per layer:

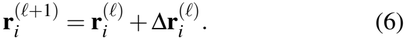

These updated coordinates determine the distances used by the next layer. Graph connectivity and the Atom14 inputs remain defined by the original structure.

After the four layers, a final graph-transformer refinement block [17] produces the residue representations {**h**_*i*_}_*i*∈*V*_ shared by all readouts. The complete layer equations are given in Appendix A.

### 3.3 Residue-Level Site Readouts

Active and binding sites are predicted by two independent branches with the same two-level structure. For task *t* ∈ {A, B}, a residual MLP maps **h**_*i*_ to a region state 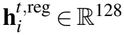 from which a first classifier predicts whether residue *i* lies in the functional region, 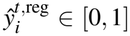. Regions are defined as the annotated site residues and their graph neighbors within 8.0 Å for active sites and 4.5 Å for binding sites. For exact-site prediction, a task-specific gated Atom14 residual is added to the region state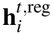. The resulting state is concatenated with the region probability and projected to a site state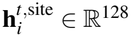, from which a second classifier predicts the exact site, 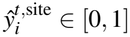 The region targets extend the annotated site residues to nearby graph neighbors, providing a broader localization target for the first prediction level.

Both levels are trained with class-weighted binary cross-entropy. We use fixed loss coefficients that assign twice the weight to region supervision:

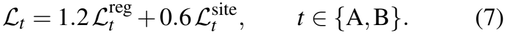

These fixed coefficients determine both the balance between the two supervision levels and the scale of each site task within the joint objective (Eq. 10). During training, the mask selecting residues for the exact-site loss gradually transitions from annotated regions to model-predicted regions, while the exact-site targets remain unchanged (Appendix B). Since the two branches are independent, a residue can be predicted as both active and binding. At inference, a residue is assigned to a site based on its site score alone (*ungated*), on agreement with the predicted region (*region-gated*), or on agreement with the region together with confident site predictions outside it (*combined*). All architecture and training hyperparameters, including the loss coefficients, were selected based exclusively on validation performance.

### 3.4 From Sites to Function

#### Enzyme readout

The EC readout pools residue representations using a learned attention network that receives active-site representations and predicted active-region and exact-site probabilities. To focus attention on potential catalytic residues while allowing contributions from the rest of the protein, we add log *π*_*i*_ to the learned attention score for residue *i*, where

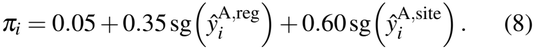

The exact-site term emphasizes predicted catalytic residues, while the region term includes their broader local environment. The positive offset ensures that every residue remains eligible for attention. The coefficients were selected using validation performance. Here, sg denotes the stop-gradient operator, which prevents the EC loss from changing the site probabilities through this explicit prior. The probability inputs to the learned attention network remain differentiable.

The pooled representation is concatenated with the mean of the active- and binding-region representations over all residues, providing global protein context. The resulting representation is decoded hierarchically. EC1, EC2, and EC3 denote the class, subclass, and sub-subclass levels of the Enzyme Commission hierarchy, respectively. EC1 is predicted first; its probabilities condition the EC2 prediction, whose probabilities then condition EC3. A prototype-based decoder is trained alongside the hierarchical decoder. The decoder used at inference—hierarchical, prototype-based, or their equal-weight probability average—is selected on the validation set.

#### Ligand readout

For a pocket *P*, the ligand readout pools the binding-branch states at both levels and combines them into a pocket representation,

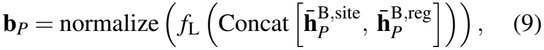

where 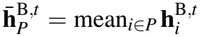 for *t* ∈ {reg, site}, *f*_L_ is a trainable MLP, and normalize denotes *L*_2_ normalization. Ligand classes from *Y*^L^ are then assigned to **b**_*P*_ by a classification MLP and a prototype-based classifier. The classifier used at inference (MLP, prototype-based, or their average) is selected on the validation set. The input contains no ligand structure, fingerprint, or candidate list. In the oracle setting, *P* is an annotated pocket; in the end-to-end setting, pockets are the connected components of the predicted binding-region mask with at least three residues. During training, an auxiliary path additionally classifies predicted pockets: those matched to an annotated pocket receive its labels, and unmatched ones receive down-weighted negative targets. This exposes the readout to the pockets it encounters at inference and penalizes ligand predictions on spurious pockets. Additional representation losses are described in Appendix B.

### 3.5 Training Objective

All four tasks are trained jointly from the first epoch,

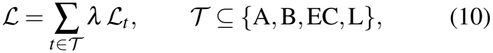

with *λ* = 0.25 for every enabled task. The EC and ligand losses include the auxiliary terms described above (Appendix B). Task-specialized variants, used in our ablations (Section 4.2), train the same architecture on a subset *T*.

## 4 Experiments

### 4.1 Experimental Setup

#### Dataset

We use a structure-annotated version of ProTADGen [1], referred to here as ProTADGen-10. The source dataset was constructed using MMseqs2 clustering at a nominal 10% sequence-identity threshold [1, 19]. Structures are taken from the AlphaFold Protein Structure Database (6,601 proteins) and AlphaFold Server (347 proteins) [11, 20]. We used the predefined protein-level training, validation, and test partitions of ProTADGen-10. After structural and annotation quality control, 5,558 training, 694 validation, and 696 test proteins remained. All retained proteins preserved their original partition assignments. No identical sequences occur across sets, although one test sequence is contained in a longer training sequence (Appendix C). Table 1 summarizes the supervision available for each task.

**Table 1.** Dataset statistics per split. Counts refer to proteins unless stated otherwise. Ligand cohorts use either the full vocabulary of 29 classes or the 25 classes shared with ErePOC and DrugCLIP.

|  | Train | Validation | Test |
|---|---|---|---|
| Proteins (active sites) | 5,558 | 694 | 696 |
| Binding-positive proteins | 3,359 | 396 | 421 |
| EC3-annotated proteins | 4,938 | 603 | 607 |
| EC3 labels | 5,254 | 646 | 667 |
| *Ligands, 29 classes* |  |  |  |
| Proteins | 2,784 | 315 | 346 |
| Pockets | 4,024 | 452 | 492 |
| Pocket labels | 4,297 | 475 | 526 |
| *Ligands, matched 25 classes* |  |  |  |
| Proteins | 2,691 | 305 | 338 |
| Pockets | 3,875 | 439 | 482 |

#### Annotations

Active-site labels are provided with the ProTADGen-10. Binding-site labels are derived from UniProt binding-residue annotations [21], mapped to the structures after checking sequence position and amino-acid identity, and the binding task is trained and evaluated on proteins with at least one annotated binding residue. EC labels are the first three levels of each protein’s EC annotations, giving vocabularies of 7, 60, and 104 classes for EC1, EC2, and EC3 respectively.

All 29 ligand labels are ChEBI identifiers. Some denote a single chemical entity, others a broader category. ErePOC and DrugCLIP represent each candidate class by a molecular structure, as a fingerprint and as a three-dimensional encoding respectively, so every class they score must correspond to one defined molecule. Four labels (divalent metal cation, iron cation, DNA, and heme) are categories spanning many distinct molecules, and no single structure represents them; we therefore compare with these two methods on the remaining 25 classes (Appendix C). ProtFunc requires no candidate structure, so all 29 classes remain in its prediction vocabulary.

#### Baselines

We compare ProtFunc with specialist methods for each task: MERA for active sites [1]; CLAPE-SMB, MPBind, and AF2BIND for binding sites [2–4]; CLEAN and TopEC for EC3 [7, 13], where TopEC receives the annotated active-site center as input; and ErePOC and DrugCLIP for oracle ligand classification on the matched cohort [5, 6], where both receive the annotated pocket and score the 25 candidate classes. For end-to-end ligand prediction, we build a detector–classifier cascade in which MPBind predicts binding residues and ErePOC classifies the resulting pockets. Its 25 output classes are mapped into the 29-class vocabulary, so labels of the four unsupported classes count as false negatives, and it is evaluated with the same matching and counting rules as ProtFunc (Section 3.1). To ensure a common setting, all specialists were retrained on our training set, with checkpoints and decision thresholds selected on the validation set. Pretrained feature encoders were kept frozen, except for DrugCLIP, whose pretrained encoders were fine-tuned. These are therefore adapted implementations rather than the published models (Appendix D). For EC3 and ligand classification, we also evaluate a baseline based solely on class frequencies in the training set. Every protein in EC3 classification and every pocket in ligand classification receives the same class scores, with higher scores assigned to more frequent classes. This baseline uses no sequence or structural features and shows the performance obtainable from class frequencies alone.

#### Training and model selection

ProtFunc is trained with AdamW [22] (learning rate 3 *×* 10^−4^, weight decay 10^−4^, gradient-norm clipping at 0.5) on batches of eight proteins for at most 200 epochs. The learning rate is halved after 8 epochs without validation improvement, and training stops after 16. Checkpoints are selected on the validation set by the mean over tasks of (F1 + Hits@1)*/*2, where the ligand term uses annotated pockets, so that end-to-end performance does not influence model selection. All decision rules and thresholds are fixed on the validation set before testing. We train three seeds and report their mean and standard deviation. Further settings, including the sampler and normalization, are given in Appendix A.

### 4.2 Ablation Studies

We perform six loss ablations by omitting task-specific terms from the joint loss (Eq. 10). Two variants retain active-site and enzyme supervision, *T* = {A, EC} , or binding-site and ligand supervision, *T* = {B, L} . The other four retain a single task-specific loss *ℒ*_*t*_, using *T* = {*t*} for *t* ∈ {A, B, EC, L}. The coefficient of every enabled term remains *λ* = 0.25; the remaining coefficients are not renormalized after removing a term. All six loss ablations are evaluated on the test set.

In the ligand-only ablation, *T* = {L} , the binding-site loss *ℒ*_B_ is omitted. The binding branch therefore receives no direct site supervision, but still generates the pockets used for end-to-end ligand prediction.

Four architectural ablations separately remove the ESM-2 stream, all Atom14 contributions, the 42-dimensional residue-descriptor stream, or edge conditioning, while retaining the complete task set *T* = {A, B, EC, L} . Removing edge conditioning also disables coordinate updates, while graph connectivity remains unchanged. These architectural ablations are evaluated on the validation set and reported in Appendix F. For a fair comparison, every ablation uses the same model seed and data split as the joint model.

#### Evaluation metrics

For residue-level tasks, we report micro-F1 over all residue decisions, exact Hits@1, and average precision (AP) of the raw site scores. Exact Hits@1 is the fraction of proteins whose top-ranked residue is an annotated site. For EC3 and ligand classification, we report micro-F1, macro-F1, and Hits@*k*, where Hits@*k* is the fraction of proteins or pockets with at least one correct class among the top *k* predictions. We additionally report AP for EC3. End-to-end ligand metrics follow the matching and counting rules of Section 3.1, including false negatives from missed pockets and false positives from unmatched predicted pockets.

For each ablation, we calculate paired differences relative to the joint model using the three matched model/data seed pairs. We report the mean difference and its 95% Student-*t* confidence interval.

### 4.3 Comparison with Specialist Methods

Table 2 compares residue-level localization; ProtFunc results are means over three training seeds. On the threshold-based metrics, F1 and exact Hits@1, ProtFunc exceeds MERA for active sites, while for binding sites its values lie between those of CLAPE-SMB and MPBind.

**Table 2.** Residue-level localization on the test set (696 proteins for active sites, 421 for binding sites). ProtFunc is the joint model; subscripts denote variants trained on a task subset (Eq. 10). Mean ± SD over three seeds; best values per task in bold.

| Method | F1 | Hits@1 | AP |
|---|---|---|---|
| *Active sites* |  |  |  |
| MERA | 0.869 | 0.899 | **0.878** |
| ProtFunc | 0.870 ±.009 | 0.908 ±.012 | 0.780 ±.031 |
| ProtFunc<sub>A</sub> | **0.885** ±.003 | **0.919** ±.004 | 0.858 ±.009 |
| ProtFunc<sub>A+EC</sub> | 0.881 ±.004 | 0.907 ±.011 | 0.667 ±.255 |
| *Binding sites* |  |  |  |
| AF2BIND | 0.366 | 0.504 | 0.292 |
| CLAPE-SMB | 0.721 | **0.869** | **0.755** |
| MPBind | **0.739** | 0.857 | 0.745 |
| ProtFunc | 0.730 ±.005 | 0.860 ±.010 | 0.676 ±.010 |
| ProtFunc<sub>B</sub> | 0.728 ±.007 | 0.849 ±.006 | 0.668 ±.014 |
| ProtFunc<sub>B+L</sub> | 0.729 ±.010 | 0.857 ±.014 | 0.686 ±.019 |

The specialists achieve higher AP, by 7 to 10 points across the three site comparisons. AP is computed from the raw exact-site scores, whereas F1 and Hits@1 use the validation-selected thresholds and decision rule, which can restrict exact-site predictions to residues inside a predicted region (Appendix E). ProtFunc therefore ranks residues less well than it classifies them.

AP is calculated from raw exact-site scores, whereas F1 uses the validation-selected thresholds and site decision rule. This rule can incorporate region gating, which restricts exact-site predictions to residues within a predicted functional region (Appendix E).

For EC3 (Table 3), the joint model reaches a micro-F1 of 0.831, compared with 0.820 for CLEAN, and a higher AP (0.856 vs. 0.844), while CLEAN achieves a higher Hits@1 (0.863 vs. 0.849). TopEC, adapted to EC3 and given the annotated active-site center, reaches 0.612, and all methods far exceed the training-frequency prior (0.136). Together, these results show that a single model can provide site and enzyme predictions close to those of dedicated specialists, while the specialists retain an advantage on some ranking metrics.

**Table 3.** EC3 classification on the test set (607 proteins, 667 labels). Prior is a training-frequency prior; TopEC receives the annotated active-site center. Naming as in Table 2; mean ± SD over three seeds; best values in bold.

| Method | Micro-F1 | Hits@1 | AP |
|---|---|---|---|
| Prior | 0.136 | 0.125 | – |
| CLEAN | 0.820 | 0.863 | 0.844 |
| TopEC | 0.612 | 0.611 | 0.622 |
| ProtFunc | 0.831 ±.007 | 0.849 ±.003 | 0.856 ±.007 |
| ProtFunc<sub>EC</sub> | **0.851** ±.007 | **0.865** ±.004 | **0.866** ±.005 |
| ProtFunc<sub>A+EC</sub> | 0.829 ±.013 | 0.841 ±.017 | 0.858 ±.009 |

### 4.4 Oracle and End-to-End Ligand Prediction

When no pocket annotation is available, a model has to find where a ligand could bind before it can assign a ligand class. One option is to pass the pockets found by a separate detector to a ligand classifier. We asked whether ProtFunc could do better by learning pocket localization and ligand assignment together.

ProtFunc outperformed the MPBind–ErePOC cascade when both systems had to find the pockets (Table 4). Across the same 492 reference pockets, ProtFunc reached a micro-F1 of 0.739 ± 0.008, compared with 0.602 for the cascade, an improvement of approximately 23% relative to the cascade. Hits@1 also increased, from 0.754 to 0.789 ± 0.014. Both systems were evaluated under the same rules. The four classes outside the cascade’s vocabulary account for only 1.9% of the test labels. Restricting the cascade’s targets to the 25 shared classes while keeping all 492 reference pockets raised its micro-F1 to 0.609.

**Table 4.** End-to-end ligand prediction on the test set. Both pipelines predict pockets without pocket annotations as input and are evaluated against the same 492 reference pockets and 29 ligand classes. ProtFunc entries show mean ± SD over three training seeds; the cascade entry describes one fitted configuration. Macro-F1 averages over all 29 classes, assigning zero to undefined class F1 values. The highest value in each column is shown in bold.

| Method | Micro-F1 | Macro-F1 | Hits@1 |
|---|---|---|---|
| MPBind → ErePOC | 0.602 | 0.335 | 0.754 |
| ProtFunc | **0.739** ±.008 | **0.560** ±.021 | 0.789 ±.014 |
| ProtFunc<sub>L</sub> | 0.512 ±.098 | 0.369 ±.069 | 0.438 ±.077 |
| ProtFunc<sub>B+L</sub> | 0.735 ±.012 | 0.536 ±.019 | **0.792** ±.003 |

Table 5 shows how well the classifiers assign ligand labels when the pocket is already known. ProtFunc reached a micro-F1 of 0.855 ± 0.011 across its full 29-class vocabulary. On the 25-class annotated-pocket cohort, ErePOC reached 0.831 micro-F1 and 0.917 Hits@1, and DrugCLIP reached 0.577 micro-F1. These scores describe performance on different target sets; the head-to-head result above compares the complete pipelines on the same reference pockets.

**Table 5.** Ligand classification given annotated test pockets (oracle setting). The 25-class panel uses 482 pockets with at least one label in the shared vocabulary. The 29-class panel uses all 492 reference pockets and the full ProtFunc vocabulary. In the 29-class panel, macro-F1 averages over all 29 classes, assigning zero to undefined class F1 values. ProtFunc entries show mean ± SD over three training seeds; DrugCLIP and ErePOC each contribute one fitted configuration. The highest value in each column is shown in bold within each panel.

| Method | Micro-F1 | Macro-F1 | Hits@1 |
|---|---|---|---|
| *Shared vocabulary: 25 classes* |  |  |  |
| Prior | 0.292 | – | 0.280 |
| DrugCLIP | 0.577 | 0.310 | 0.724 |
| ErePOC | **0.831** | **0.625** | **0.917** |
| *Full vocabulary: 29 classes* |  |  |  |
| Prior | 0.286 | – | 0.274 |
| ProtFunc | 0.855 ±.011 | 0.675 ±.030 | 0.866 ±.011 |
| ProtFunc<sub>L</sub> | **0.878** ±.012 | **0.719** ±.010 | **0.904** ±.015 |
| ProtFunc<sub>B+L</sub> | 0.858 ±.018 | 0.675 ±.004 | 0.863 ±.008 |

### 4.5 Task Ablations

Figure 2 shows how test performance changes when task-specific terms are omitted from the joint loss. With only the active-site loss, mean active-site F1 rises by 1.5 points; with only the EC loss, mean EC3 micro-F1 rises by 2.0 points. Keeping both losses yields scores close to the joint model on both tasks. Binding-site F1 changes little when training uses the binding loss alone or pairs it with the ligand loss. ProtFunc values are reported as mean ± sample standard deviation over three training seeds.

**Figure 2.**
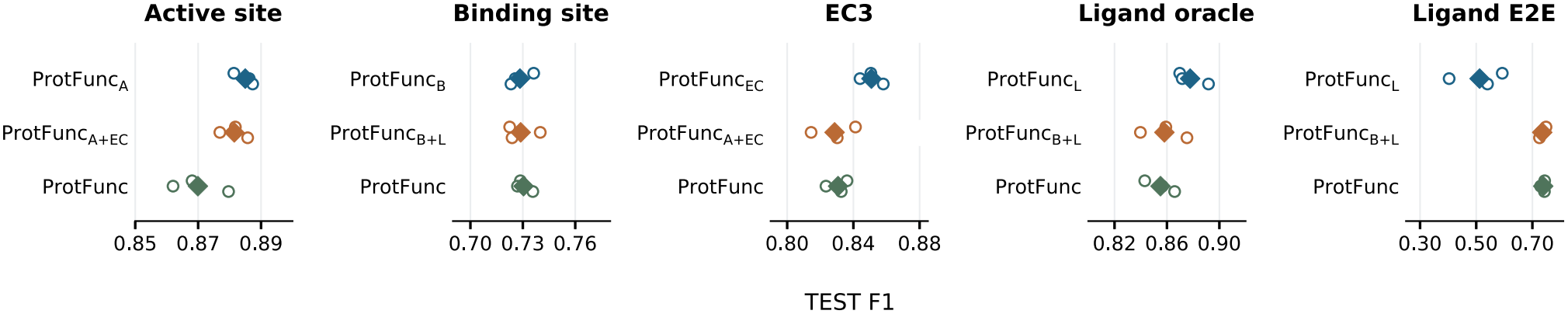
Test F1 of ProtFunc and its task-specialized variants (naming as in Table 2). Circles show individual seeds and diamonds their means; the end-to-end panel uses a wider scale. In ProtFunc_L_, the binding branch receives no direct supervision. Paired intervals are reported in Appendix F.

The clearest effect appears when the model has to find its own pockets. With the ligand loss alone, Hits@1 on annotated pockets rises from 0.866 ± 0.011 to 0.904 ± 0.015 (Table 5). On predicted pockets, Hits@1 falls from 0.789 ± 0.014 to 0.438 ± 0.077, and micro-F1 falls from 0.739 ± 0.008 to 0.512 ± 0.098 (Table 4). The ligand-only ablation still uses the binding branch to form pockets, but it receives no direct binding-site supervision. When the binding-site loss is included alongside the ligand loss, end-to-end micro-F1 reaches 0.735 ± 0.012. A model that assigns ligands more accurately to annotated pockets can therefore perform worse when it must find those pockets itself.

#### Further analyses

Removing the ESM-2 stream lowers mean validation F1 for every prediction, by up to 5.19 points for active sites, whereas removing the Atom14 encoders, the structural descriptor, or edge conditioning changes F1 by less than one point, although removing edge conditioning lowers end-to-end Hits@1 by 3.61 points (Appendix F). Replacing AlphaFold Database structures with AlphaFold Server predictions for 360 test proteins changes mean F1 by less than 0.5 points on every output, despite a median C*α* RMSD of 4.91 Å between the two sources (Appendix G).

## 5 Discussion and Conclusion

### Joint and specialized models

A single ProtFunc model predicts active sites, binding sites, EC3 classes, and ligand classes with F1 close to that of dedicated specialists, and outperforms a detector–classifier cascade when ligands must be predicted end to end. The task ablations show that this does not come for free for every prediction: ProtFunc_A_ and ProtFunc_EC_ reach higher F1 on their own task on average, and the specialists rank residues better by their raw scores. The choice therefore depends on the application. When a single output is needed, a specialized model remains preferable; when several outputs are needed, or ligand prediction must start from the protein alone, the joint model provides them in one pass at close to specialist accuracy.

### Predicting ligands without annotated pockets

For an uncharacterized protein, locating the pocket is part of the prediction problem. ProtFunc uses its binding-region predictions to form pockets and assigns ligand classes to those pockets within the same model. When both systems had to find their own pockets, ProtFunc reached a micro-F1 of 0.739, compared with 0.602 for the MPBind–ErePOC cascade.

The ablation shows why the binding-site loss matters. Training with the ligand loss alone improved classification on annotated pockets, but performance dropped when the model had to locate those pockets itself. Adding the binding-site loss back recovered most of that drop. A comparison with sequential training within ProtFunc would help determine how much of the advantage comes from optimizing the two tasks together.

### Input and architecture components

Among the tested component removals, omitting ESM-2 produced the largest mean validation F1 decreases, reaching 5.19 percentage points for active-site prediction. Removing Atom14 encoding, structural descriptors, or edge conditioning individually changed mean F1 by less than one percentage point. These smaller effects were less conclusive across the three seeds. One possible explanation is overlapping information across the input streams: each ablation preserves other sources of structural context, including graph connectivity, coordinates, or the remaining features.

### Efficiency

The joint model has about 3.0 million trainable parameters, excluding the frozen ESM-2 encoder, and produces all four predictions in about 15 ms per protein at batch size eight on a RTX5060ti with 16GB VRAM, excluding feature extraction and graph construction (Appendix I). A matched comparison with the four specialist pipelines, including their feature extraction, remains to be done.

### Limitations

We retrained adapted implementations of the specialist baselines on our training split. The end-to-end ligand comparison covers one detector–classifier pairing: MPBind for pocket detection and ErePOC for ligand assignment. Each ablation was trained with three matched seed pairs, which limits the precision of the estimated effects.

All experiments use the predefined ProTADGen-10 split. The source clustering used a nominal sequence-identity threshold of 10%, but we did not verify that every training–test pair falls below this threshold (Section 4.1).

Incomplete annotations also affect the site metrics: a prediction at an unannotated residue counts as a false positive even if the residue has an unrecorded functional role. The ligand readout predicts only the 29 classes defined from the training data, some of which are broad chemical categories. Enzyme predictions are limited to EC3.

### Conclusion

In this work, we addressed protein function prediction across residue, pocket, and protein scales with a single model. We introduced ProtFunc, which passes predicted active- and binding-site states to its enzyme and ligand predictions, so that functional classification requires no annotated sites at inference. ProtFunc predicts all four outputs with F1 close to that of dedicated specialists and outperforms a detector–classifier cascade in end-to-end ligand prediction. Training with the ligand loss alone improved classification on annotated pockets but reduced end-to-end performance. Including the binding-site loss recovered most of that drop. A next step is to use ProtFunc’s learned site and function representations to guide generative models towards proteins with specified functional properties.

## Data and code availability

The code for training, evaluation, and analysis, together with trained model weights and per-run results, will be released upon publication and is available from the authors on request. Protein structures were obtained from the AlphaFold Protein Structure Database and AlphaFold Server, and annotations from UniProt and the ProTADGen-10 benchmark.

## Use of generative AI

ChatGPT (OpenAI) assisted with software development and drafting of analysis-scripts. The authors checked the code.

## Acknowledgements

This work was supported by the Deutsche Forschungsgemeinschaft (DFG, German Research Foundation) – TRR 387/1 – 514894665 (T.S.).

## A Implementation Details

### Residue features

The structural descriptor **x**_*i*_ ∈ ℝ^42^ contains a 21-channel amino-acid encoding (including an unknown-residue channel), seven physicochemical Meiler descriptors, three ExPASy-derived properties, three secondary-structure channels, absolute and relative solvent accessibility, and sine/cosine encodings of the backbone torsions *φ* and *ψ* and the first side-chain torsion *χ*_1_. The sequence and descriptor projectors have dimensions 1280 *→* 128 *→* 128 and 42 *→* 128 *→*128, and both use normalization, GELU activation, and dropout (0.3 for the sequence stream, 0.1 for the descriptor stream). The two streams are then fused by the feature-wise gate of Section 3.2.

### Edges

Spatial contacts use fixed cutoffs of 7.5 Å between C*α* atoms and 4.5 Å between side-chain centroids. Each connection is represented in both directions. The edge attribute vector **u**_*ij*_ ∈ ℝ^32^ contains five distance channels, sixteen radial-basis channels, the normalized sequence separation, three side-chain orientation features, and seven multi-hot interaction-type channels, so that one residue pair can satisfy several interaction criteria. No *k*-nearest-neighbor edges are added, so the corresponding type channel is unused.

### Atom14 encoders

Heavy-atom coordinates are stored in the Atom14 format [10], which allocates fourteen atom slots per residue; a mask marks unused slots and missing atoms. The residue encoder expresses atom coordinates in a local frame centered on C*α*, whose first axis follows the C*α*–C direction, whose second axis follows the C*α*–N direction after removing its component along the first, and whose third axis is their cross product. When no valid frame can be built, local coordinates are set to zero and validity indicators record this. Each atom is represented by its three local coordinates, its distance from C*α*, two validity indicators, and 16-dimensional atom-slot and amino-acid embeddings. This 38-dimensional vector is projected to 64 dimensions, processed by a one-layer transformer with four heads over the atoms of a residue, and summarized by masked mean and maximum pooling into **a**_*i*_ ∈ ℝ^128^. Learned gates control its residual contributions to the structural stream and to the site branches. The pair encoder summarizes the heavy-atom geometry of each connected residue pair in a 44-dimensional descriptor, which a 44 *→* 64 *→* 32 MLP converts into a correction added to the projected edge representation. The residual contributions of both encoders are initialized to zero, and both use the input coordinates throughout.

### Message-passing layer

At layer *ℓ* ∈ {0, 1, 2, 3}, each residue has a representation **h**_*i*_ ∈ ℝ^128^ and an internal coordinate **r**_*i*_ ∈ ℝ^3^, and each directed edge from *j* to *i* has a representation **e**_*ij*_. We omit the layer index for readability and denote the incoming neighbors of residue *i* by *N*(*i*). With *η*_*ij*_ as in Eq. 5, using 16 radial-basis channels spanning 20 Å, learned linear projections of BN_attn_(**h**_*i*_) produce query, key, and value vectors of width 32 for four attention heads:

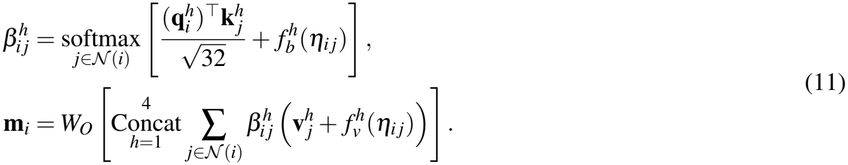

Here, *h* indexes the attention heads, 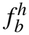 produces a scalar attention bias, and 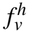 produces a 32-dimensional edge-conditioned message contribution. The learned projection *W*_*O*_ maps the concatenated head outputs to the message **m**_*i*_ ∈ ℝ^128^.

A learned gating MLP *f*_*g*_, followed by the sigmoid function *σ* , controls the message residual. A feed-forward residual then updates the residue representation, followed by an edge-state update:

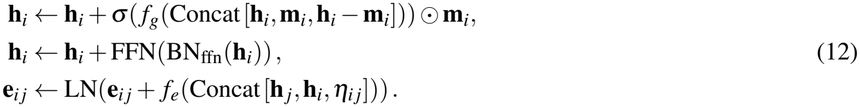

The symbol ⊙ denotes element-wise multiplication, FFN is a 128 *→* 512 *→* 128 feed-forward network, and *f*_*e*_ is the edge-update MLP. The separate layers BN_attn_ and BN_ffn_ apply node-wise batch normalization. Training statistics aggregate residue activations within the eight-protein batch; inference uses fixed statistics recalibrated on training data. LN denotes layer normalization, which is used for the edge-state update and sequence–structure fusion.

Finally, attention weights averaged over heads, 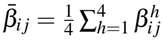, weight the coordinate update:

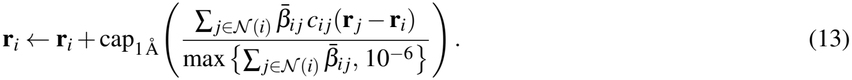

The operator cap_1Å_ preserves the direction of its argument and limits its norm to 1 Å. An MLP predicts the scalar coefficient *c*_*ij*_ from the updated residue and edge representations and the current distance features. Its output is softly clipped and scaled by 0.05. The final layer of this MLP is initialized to zero, so coordinate updates initially vanish. After the four geometric layers and a final batch normalization, an edge-aware graph-transformer refinement block [17] produces the residue representations used by all readouts.

**Table S1:**
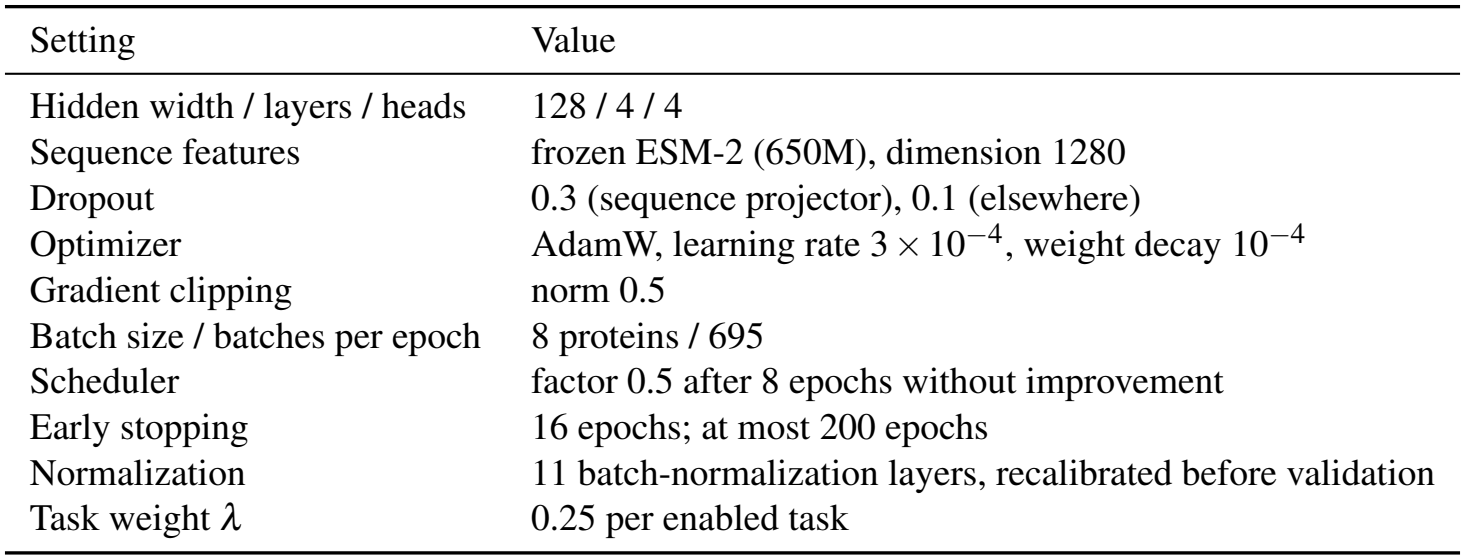
Main architecture and training settings of ProtFunc.

| Setting | Value |
|---|---|
| Hidden width / layers / heads | 128 / 4 / 4 |
| Sequence features | frozen ESM-2 (650M), dimension 1280 |
| Dropout | 0.3 (sequence projector), 0.1 (elsewhere) |
| Optimizer | AdamW, learning rate 3 × 10<sup>−4</sup>, weight decay 10<sup>−4</sup> |
| Gradient clipping | norm 0.5 |
| Batch size / batches per epoch | 8 proteins / 695 |
| Scheduler | factor 0.5 after 8 epochs without improvement |
| Early stopping | 16 epochs; at most 200 epochs |
| Normalization | 11 batch-normalization layers, recalibrated before validation |
| Task weight *λ* | 0.25 per enabled task |

### Readouts

Each site branch uses a residual MLP and a sigmoid classifier to predict the region probability. The exact-site branch then adds a task-specific gated Atom14 residual to the region state and uses the updated state and the region probability to predict the exact-site score. The EC readout combines its attention-pooled representation with the global mean of the active- and binding-region states through a 256 → 128 → 128 MLP. In the hierarchical decoder, the sigmoid probabilities of each EC level are embedded as additional input to the next level. The prototype decoder maps the same representation to a normalized 128-dimensional embedding and scores learned EC3 prototypes by scaled cosine similarity. The ligand prototype classifier uses one to four prototypes per class, initialized from training pockets, with trainable anchor residuals and slow anchor updates, and is supported by a detached memory bank of training pockets. Pocket and class thresholds of the ligand readout are calibrated separately on the validation set.

### Training configuration

Table S1 lists the main settings. A seeded sampler draws batches of eight proteins with replacement, using training ligand annotations to encourage positive pairs, and yields 695 batches per epoch; the same sampler is used in every ablation. Each batch with supervision for at least one enabled task contributes one optimizer update, and batches without applicable supervision are skipped. In task ablations, parameters unused by the enabled readouts are frozen, while intermediate site paths needed by the EC or ligand readouts remain trainable. Eleven batch-normalization layers normalize residue representations over all residues of a batch [23]. Before each validation, their statistics are recomputed on a fixed training-only sampling stream [24], averaging batch means and unbiased within-batch variances [25]. The three model/data seed pairs are 42/1337, 123/1338, and 2026/1339, and the selected checkpoints of the joint model are from epochs 78, 72, and 108. For seed 123, epoch 72 was the best checkpoint before the first early stop at epoch 88.

## B Loss Functions

### Site losses

Both levels of each site branch use binary cross-entropy with positive weights *w*_+_ = min{*N*_−_*/*(*N*_+_ + 1), 100}, computed on the training set separately for each target, where *N*_+_ and *N*_−_ are the numbers of positive and negative residues. The exact-site term is active from the first epoch, and its supervision mask transitions from annotated to predicted regions over epochs 5 to 20. Proteins without binding annotations are masked from the binding loss, while unannotated residues on binding-positive proteins act as negatives.

### EC and ligand losses

The EC loss combines binary cross-entropy at the three EC levels with a class-level neighborhood component analysis (NCA) term and a ranking term between related EC3 classes, and the prototype decoder adds its own cross-entropy and NCA terms. The ligand loss combines binary cross-entropy on annotated pockets and on predicted pockets, family classification over 14 ligand families, supervised contrastive learning, prototype and memory-bank terms, and regularizers on the prototypes. Unmatched predicted pockets receive down-weighted all-negative targets. Table S2 lists all coefficients; each task loss is additionally weighted by *λ* = 0.25 (Eq. 10).

## C Dataset Details

### Split and quality control

The ProTADGen-10 split assigns 5,568, 696, and 696 proteins to training, validation, and testing. No identical full-length sequences occur across sets, but an audit identified a test sequence contained within a longer training sequence, so a strict cross-set identity limit has not been established. Quality control removes eleven entries without usable structures, all unusually long (5,061 to 35,213 residues), and one training entry whose active-site residues could not be mapped, leaving 5,558, 694, and 696 proteins. The structural inventory contains 6,948 proteins, 6,601 from the AlphaFold Protein Structure Database and 347 from AlphaFold Server, and is shared by all runs.

### Label construction

Binding labels are mapped from UniProt annotations after verifying sequence position, amino-acid identity, and local context, and ambiguous assignments are excluded. EC labels are fully numerical EC1, EC2, and EC3 prefixes, retaining multiple labels per protein; 88 of the 104 EC3 classes occur in the test set. Ligand labels are normalized ChEBI identifiers reconstructed from UniProt binding features, aligned with at least 98% identity and 80% coverage of the canonical sequence, followed by residue and local-context checks. The vocabulary contains 29 classes grouped into 14 families, of which 26 classes occur in the test set. The target of a pocket is the union of the labels on its annotated residues, so pockets can be multi-label.

**Table S2:** Loss coefficients within each task. BCE: binary cross-entropy; NCA: neighborhood component analysis.

| Task | Term | Coefficient |
|---|---|---|
| Active / binding sites | Region BCE / exact-site BCE | 1.2 / 0.6 |
| EC | EC1 / EC2 BCE | 0.05 / 0.10 |
|  | EC3 BCE / NCA / ranking | 0.20 / 0.10 / 0.10 |
|  | Prototype EC3 BCE / NCA | 0.10 / 0.10 |
| Ligand | Annotated pockets: MLP / prototype BCE | 0.15 / 0.10 |
|  | Predicted pockets: MLP / prototype BCE | 0.05 / 0.025 |
|  | Family BCE | 0.05 |
|  | Supervised contrastive | 0.10 |
|  | Prototype NCA / ranking | 0.20 / 0.15 |
|  | Memory-bank NCA / hard ranking | 0.05 / 0.05 |
|  | Prototype commitment / diversity | 0.04 / 0.01 |

**Table S3:** Specialist configurations. Trained components are randomly initialized unless stated otherwise; feature encoders are frozen.

| Method | Trained component | Pretrained features | Input |
|---|---|---|---|
| MERA | Full task model | ESM-1b, ESM2Text, BioMedBERT | Sequence windows (1,000) |
| CLAPE-SMB | CNN head | ESM-2 | Sequence windows (1,000) |
| MPBind | ClofNet3Di predictor | ProtT5, ProstT5 | Graph windows (512) |
| AF2BIND | Linear classifier | AlphaFold2 pair features | Windows (400) |
| CLEAN | Projection head | ESM-1b | Sequence (≤1,022) |
| HIT-EC | Full transformer | – | Sequence (≤1,023) |
| TopEC | SchNet and EC3 head | – | 100 residues around active center |
| ErePOC | MLP | ESM-2 | Annotated pocket, 25 classes |
| DrugCLIP | Fine-tuned Uni-Mol encoders | Uni-Mol | Annotated pocket, 25 classes |

### Matched ligand cohort

Four native classes are excluded from the matched cohort: divalent metal cation (CHEBI:60240), Fe cation (CHEBI:24875), DNA (CHEBI:16991), and heme (CHEBI:30413). For these, no unique default molecular structure could be obtained from ChEBI to build fingerprint and DrugCLIP inputs; this does not imply that their structures are unknown. ProtFunc can predict them because it requires no candidate structures. Pockets without a label in the remaining 25 classes are excluded, as are proteins left without pockets. ErePOC is trained on one row per pocket–ligand association, giving 4,131, 459, and 516 rows for training, validation, and testing.

## D Specialist Baselines

### Common protocol

All specialist scores were generated in this study by fitting task-specific implementations on our training set; published task checkpoints were not applied to the test set. Validation controlled checkpoint selection, decision thresholds, and early stopping, using the selection score 0.5 F1 + 0.5 Hits@1 with a patience of 16 epochs. CLEAN instead runs for a fixed budget of 1,500 class-balanced updates, and HIT-EC completes at least 80 epochs before early stopping. CLEAN and ErePOC build class prototypes, and MERA retrieves reference proteins, from the training set only; an audit confirmed that the retrieval index of MERA contains no validation or test proteins. Possible overlap with the pretraining corpora of the feature encoders has not been assessed. Tables S3 and S4 summarize the configurations.

### Method-specific notes

All three binding methods are evaluated on the same 421 test proteins with 4,038 annotated binding residues, but the sequence-based CLAPE-SMB scores 266,502 residues and the structure-based MPBind and AF2BIND score 250,294. One training protein (P49762) could not be processed by MPBind and AF2BIND. ErePOC is evaluated per physical pocket, treating all its annotated ligands as correct, with the same residue input for every candidate label. DrugCLIP is trained directly on unique pockets with all their ligands as positives. TopEC replaces its native single-label objective with a 104-label binary cross-entropy for EC3.

### HIT-EC

A HIT-EC-derived EC3 adaptation, trained from scratch on our training set, reaches a micro-F1 of 0.243, a Hits@1 of 0.247, and an AP of 0.184. We have not isolated the effects of training-set size, convergence, and implementation changes relative to the published method, so this result describes our adaptation only and is not included in the main comparison.

**Table S4:** Specialist optimization settings and selected epochs.

| Method | Optimizer | Learning rate | Selected epoch |
|---|---|---|---|
| MERA | Adam | 10<sup>−3</sup> | 36 |
| CLAPE-SMB | AdamW | 10<sup>−4</sup> | 23 |
| MPBind | AdamW | 10<sup>−4</sup> | 40 |
| AF2BIND | Adam | 10<sup>−3</sup> | 5 |
| CLEAN | Adam | 5 × 10<sup>−4</sup> | 1,106 |
| HIT-EC | AdamW | 8.75 × 10<sup>−5</sup> | 11 |
| TopEC | Adam | 10<sup>−3</sup> | 75 |
| ErePOC | Adam | 10<sup>−3</sup> | 110 |
| DrugCLIP | Adam | 10<sup>−3</sup> | 79 |

**Table S5:**
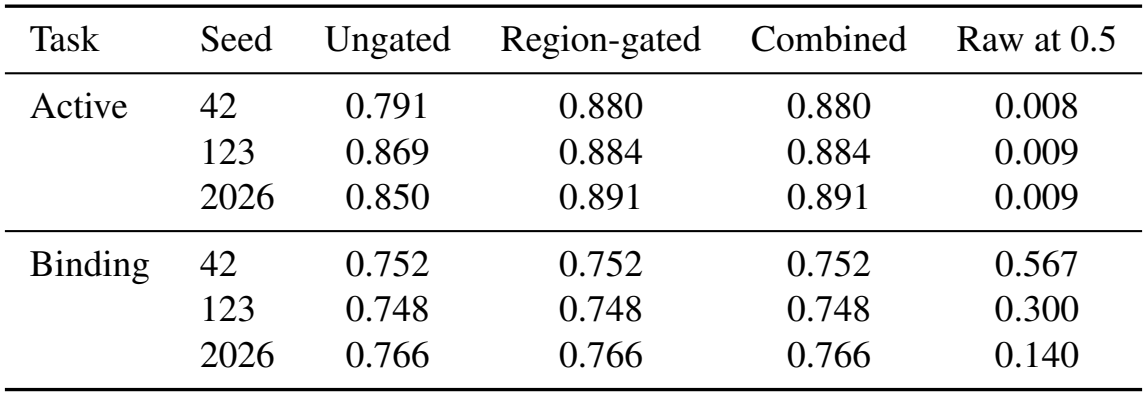
Site F1 on the validation set for each seed of the joint model and each decision rule. The last column applies a fixed threshold of 0.5 to the raw site scores.

### Cascade and prior

The end-to-end cascade combines the same MPBind and ErePOC checkpoints as the single-task comparisons. Its ligand threshold is reselected on the validation set under the complete counting rule, giving a test micro-F1 of 0.602; with the threshold selected for the oracle setting, it reaches 0.590. Sixteen validation and ten test labels belong to the four classes it cannot predict. Restricting the targets to the 25 shared classes on the same 492 pockets raises its micro-F1 to 0.609. The training-frequency prior ranks labels by their training frequency and predicts the same top-*k* labels for every sample, with *k* = 2 selected on the validation set for both EC3 and ligands.

## E Site Decision Rules

Table S5 decomposes site F1 on the validation set by decision rule. For active sites, region gating raises F1 from 0.837 to 0.885 on average, whereas the three rules give nearly identical F1 for binding sites. Applying a fixed threshold of 0.5 to the raw site scores performs poorly, because positive weighting rescales the scores: at the population optimum, the sigmoid output for a true conditional prevalence *p* is *w*_+_ *p/*(1 *−p* + *w*_+_ *p*), so a threshold of 0.5 corresponds to *p* = 1*/*(1 + *w*_+_). Raw site scores should therefore not be interpreted as calibrated probabilities. Figure S1 shows the precision–recall curves of the raw scores, on which AP is computed.

## F Additional Results and Ablations

### Additional metrics

Table S6 reports EC3 macro-F1 and ligand Hits@3, which are omitted from the main tables. Macro-F1 is given over the 88 EC3 classes present in the test set and over the full vocabulary of 104 classes, assigning zero to classes without test examples. The specialists report macro-F1 under their own averaging conventions: 0.552 for CLEAN, 0.248 for TopEC, and 0.064 for HIT-EC.

### Task ablations

Table S7 reports the 20 paired test contrasts between the task ablations and the joint model. Each difference is the mean over seeds of 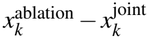 for matched seed pairs *k*, and its interval uses the standard deviation of these paired differences. Since task ablations select their own checkpoints, they can stop at different epochs and receive different numbers of updates. We also report a conservative Bonferroni correction over all 60 comparisons (20 task and 40 architecture contrasts): with two degrees of freedom, the critical value rises from 4.30 to 34.62, widening every interval by a factor of 8.05. Five of the 20 nominal task-ablation intervals exclude zero, and none does after correction.

### Architecture ablations

Table S8 and Figure S2 report the F1 differences of the four architecture ablations on the validation set. Only the removal of ESM-2 lowers F1 consistently, with intervals below zero for active sites and both ligand settings. The other removals change F1 by less than one point, with intervals that include zero. For Hits@1, the only further nominal effect is a decrease of 3.61 points in end-to-end ligand Hits@1 after removing edge conditioning ([ −6.83, −0.39]). Since this ablation also disables the coordinate updates, separating edge messages from coordinate refinement would be needed to identify which part drives the effect.

**Figure S1:**
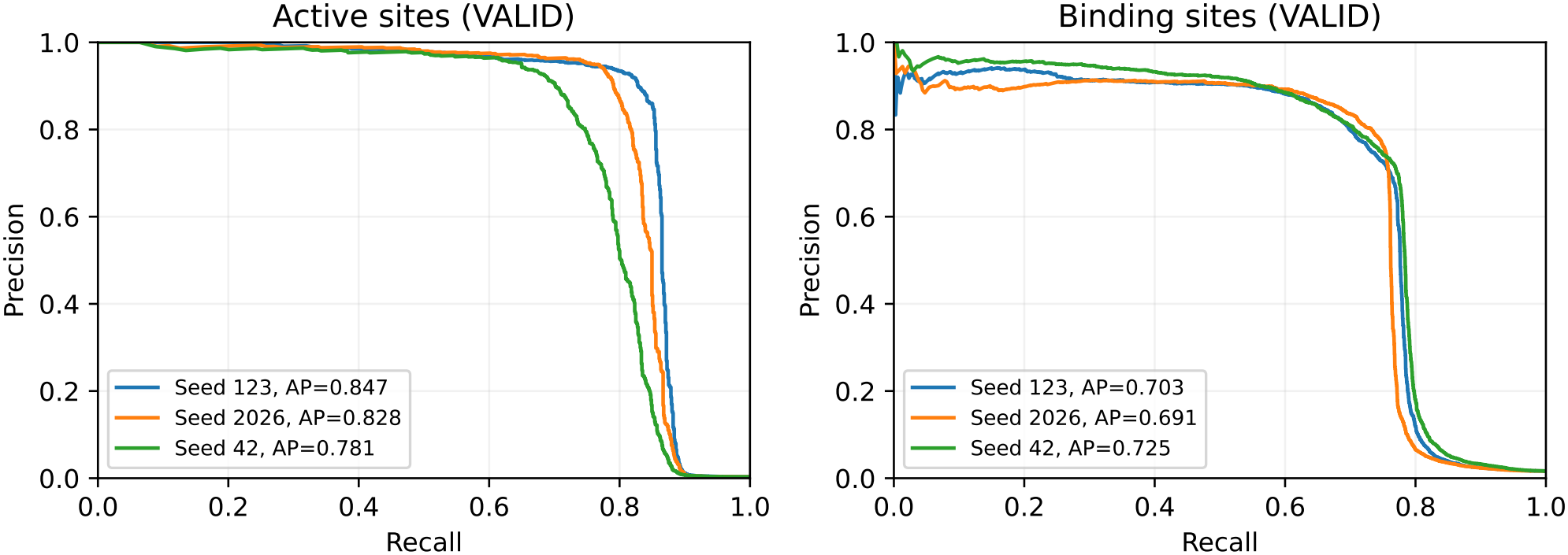
Precision–recall curves of the raw exact-site scores on the validation set for each seed of the joint model (active sites: 694 proteins; binding sites: 396 binding-positive proteins).

**Table S6:** EC3 macro-F1 and ligand Hits@3 on the test set. Naming as in Table 2; mean ± SD over three seeds.

| *EC3 macro-F1* |  |  |
| Method | 88 classes | 104 classes |
|---|---|---|
| ProtFunc | 0.622 ±.002 | 0.526 ±.002 |
| ProtFunc<sub>EC</sub> | 0.668 ±.018 | 0.565 ±.015 |
| ProtFunc<sub>A+EC</sub> | 0.631 ±.017 | 0.534 ±.014 |
| *Ligand Hits@3* |  |  |
| Method | Oracle | End-to-end |
| DrugCLIP (25 classes) | 0.836 | – |
| ErePOC (25 classes) | 0.967 | – |
| MPBind → ErePOC | – | 0.817 |
| ProtFunc | 0.930 ±.014 | 0.832 ±.005 |
| ProtFunc<sub>L</sub> | 0.949 ±.004 | 0.587 ±.057 |
| ProtFunc<sub>B+L</sub> | 0.925 ±.014 | 0.833 ±.005 |

## G Structural-Source Sensitivity

For 360 test proteins, both an AlphaFold Protein Structure Database graph and an AlphaFold Server graph are available. We evaluate the three selected checkpoints of the joint model on both, replacing structural features, coordinates, Atom14 geometry, and graph connectivity while keeping ESM-2 embeddings, targets, annotated pockets, and all validation-selected settings fixed. Pocket detection and ligand prediction are recomputed for each source. The paired cohort contains 360 active-site proteins, 222 binding-positive proteins, 316 EC3 proteins, and 257 annotated pockets in 186 proteins. A rigid alignment of paired C*α* coordinates gives a median RMSD of 4.91 Å (interquartile range [0.95, 15.97] Å); no experimental reference structure enters the comparison.

Table S9 reports the paired differences. We compute two intervals: one over the three seeds, and one from 5,000 paired protein bootstrap resamples. Mean F1 differences range from −0.31 to +0.21 points, and all F1 intervals include zero. For end-to-end Hits@1, the interval over seeds is [ −1.21, −0.09] points and the paired bootstrap interval is [ −2.07, +0.55] points. AP differences behave similarly, ranging from −0.41 to +0.48 points with all seed intervals including zero. The aggregate scores are therefore similar across sources, although individual predictions can change; the comparison does not establish statistical equivalence.

## H Numerical Checks

### Inference grouping

Since batch normalization uses fixed statistics at inference, predictions should not depend on how proteins are grouped into batches. We evaluate the full validation set with batch sizes 1, 2, 4, 8, and 16, and with reversed and shuffled order at batch size 8. Repeating the same grouping gives bitwise-identical outputs, and top-ranked decisions and pocket matches are identical across all groupings. Small score differences cross a few thresholds, changing F1 by at most 0.133 points (Table S10).

**Table S7:** Paired test differences between task ablations and the joint model, in percentage points, with nominal and Bonferroni-corrected 95% intervals over three matched seeds. Naming as in Table 2.

| Variant | Output | Metric | Δ | Nominal CI | Bonferroni CI |
|---|---|---|---|---|---|
| ProtFunc<sub>A</sub> | Active site | F1 | +1.51 | [−0.59, +3.60] | [−15.33, +18.34] |
|  |  | Hits@1 | +1.15 | [−2.12, +4.42] | [−25.17, +27.47] |
| ProtFunc<sub>A+EC</sub> | Active site | F1 | +1.16 | [−0.03, +2.35] | [−8.42, +10.74] |
|  |  | Hits@1 | −0.05 | [−4.54, +4.44] | [−36.18, +36.09] |
| ProtFunc<sub>B</sub> | Binding site | F1 | −0.21 | [−2.71, +2.30] | [−20.37, +19.95] |
|  |  | Hits@1 | −1.11 | [−4.36, +2.14] | [−27.26, +25.04] |
| ProtFunc<sub>B+L</sub> | Binding site | F1 | −0.16 | [−3.40, +3.08] | [−26.23, +25.90] |
|  |  | Hits@1 | −0.24 | [−2.01, +1.53] | [−14.48, +14.01] |
| ProtFunc<sub>EC</sub> | EC3 | F1 | +2.01 | [+0.65, +3.38] | [−8.98, +13.01] |
|  |  | Hits@1 | +1.59 | [+0.65, +2.54] | [−6.01, +9.20] |
| ProtFunc<sub>A+EC</sub> | EC3 | F1 | −0.21 | [−1.96, +1.54] | [−14.32, +13.90] |
|  |  | Hits@1 | −0.82 | [−5.79, +4.14] | [−40.75, +39.10] |
| ProtFunc<sub>L</sub> | Ligand oracle | F1 | +2.26 | [+0.69, +3.83] | [−10.36, +14.88] |
|  |  | Hits@1 | +3.86 | [−1.01, +8.73] | [−35.32, +43.04] |
| ProtFunc<sub>B+L</sub> | Ligand oracle | F1 | +0.30 | [−3.98, +4.58] | [−34.14, +34.73] |
|  |  | Hits@1 | −0.27 | [−4.68, +4.14] | [−35.76, +35.22] |
| ProtFunc<sub>B+L</sub> | Ligand end-to-end | F1 | −0.35 | [−3.37, +2.66] | [−24.61, +23.91] |
|  |  | Hits@1 | +0.27 | [−2.98, +3.52] | [−25.85, +26.39] |
| ProtFunc<sub>L</sub> | Ligand end-to-end | F1 | −22.64 | [−44.94, −0.34] | [−202.08, +156.80] |
|  |  | Hits@1 | −35.16 | [−53.93, −16.40] | [−186.13, +115.81] |

**Table S8:** Validation F1 differences between architecture ablations and the joint model, in percentage points, with nominal 95% intervals over three matched seeds. Positive values favor the removal. All ablations optimize all four tasks.

| Removal | Active | Binding | EC3 | Ligand oracle | Ligand E2E |
|---|---|---|---|---|---|
| ESM-2 | −5.19 | −4.07 | −3.84 | −3.43 | −4.20 |
|  | [−8.00,−2.37] | [−8.94,+0.80] | [−7.87,+0.19] | [−5.49,−1.38] | [−4.75,−3.64] |
| Atom14 | +0.57 | +0.83 | −0.29 | +0.25 | +0.40 |
|  | [−0.35,+1.49] | [−1.23,+2.89] | [−3.71,+3.14] | [−1.71,+2.21] | [−1.34,+2.13] |
| Descriptor | +0.18 | +0.66 | +0.16 | −0.16 | −0.53 |
|  | [−0.63,+0.99] | [−1.40,+2.72] | [−2.84,+3.17] | [−3.25,+2.93] | [−3.91,+2.84] |
| Edge conditioning | +0.21 | −0.36 | +0.43 | +0.25 | −0.12 |
|  | [−0.62,+1.05] | [−2.47,+1.76] | [−2.82,+3.68] | [−2.51,+3.00] | [−2.17,+1.93] |

### Replay of validation scores

Before testing, we recompute the validation predictions of every exported model to check that it reproduces its recorded scores. For two of the three joint models and three task ablations, individual predictions lie at a decision threshold, and small numerical differences change a few decisions. We accept these cases after a bounded numerical audit on the validation set only; weights, thresholds, and evaluation rules remain unchanged, and no test information is used.

## I Runtime Profiling

The joint model contains 2,997,281 trainable parameters and 18,342 buffer elements, excluding the frozen ESM-2 encoder, which corresponds to 11.4 MiB of 32-bit weights. We profile the three selected checkpoints on the first 64 validation proteins (24,584 residues, 60 to 1,315 residues per protein) on an NVIDIA GeForce RTX 5060 Ti, with three warm-up batches and three timed repetitions per configuration. Timing covers the encoder, all four readouts, pocket formation, and ligand decoding, but excludes ESM-2 extraction, graph construction, and data loading. Table S11 reports the results. At batch size eight, the time is amortized per protein. A comparison with the specialist pipelines including their feature extraction has not been performed.

**Figure S2:**
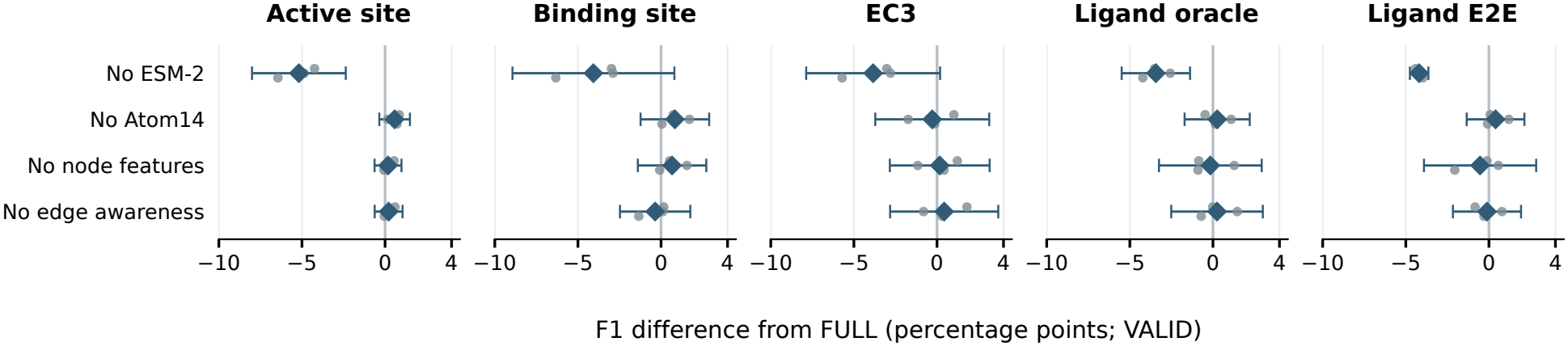
Validation F1 differences between architecture ablations and the joint model. Circles show individual seeds, diamonds the mean paired difference, and bars nominal 95% intervals over three seeds. Positive differences favor the removal.

**Table S9:** Paired differences (AlphaFold Server minus AlphaFold Protein Structure Database) on 360 test proteins, in percentage points, with nominal 95% intervals over seeds and from a paired protein bootstrap.

| Metric | Output | Δ | Seed CI | Bootstrap CI |
|---|---|---|---|---|
| F1 | Active site | +0.21 | [−1.27,+1.70] | [−0.28,+0.72] |
|  | Binding site | −0.13 | [−0.45,+0.19] | [−0.53,+0.28] |
|  | EC3 | +0.02 | [−1.53,+1.57] | [−0.63,+0.65] |
|  | Ligand oracle | −0.31 | [−1.08,+0.45] | [−1.11,+0.48] |
|  | Ligand end-to-end | −0.09 | [−2.70,+2.53] | [−1.74,+1.49] |
| Hits@1 | Active site | −0.65 | [−3.07,+1.78] | [−1.57,+0.28] |
|  | Binding site | +0.45 | [−4.03,+4.93] | [−0.78,+1.72] |
|  | EC3 | +0.11 | [−0.35,+0.56] | [−0.53,+0.82] |
|  | Ligand oracle | −0.39 | [−1.36,+0.58] | [−1.67,+0.78] |
|  | Ligand end-to-end | −0.65 | [−1.21,−0.09] | [−2.07,+0.55] |

**Table S10:** Maximum differences across all inference groupings and seeds on the validation set. Score differences are probabilities; F1 changes are in percentage points.

| Output | Max. score diff. | Max. mean abs. diff. | Max. F1 change |
|---|---|---|---|
| Active site | 1.04 × 10<sup>−5</sup> | 2.32 × 10<sup>−7</sup> | 0.000 |
| Binding site | 1.76 × 10<sup>−5</sup> | 1.28 × 10<sup>−7</sup> | 0.017 |
| EC3 | 4.65 × 10<sup>−6</sup> | 3.83 × 10<sup>−9</sup> | 0.094 |
| Ligand oracle | 6.79 × 10<sup>−6</sup> | 9.00 × 10<sup>−9</sup> | 0.126 |
| Ligand end-to-end | 5.89 × 10<sup>−5</sup> | 5.47 × 10<sup>−8</sup> | 0.133 |

**Table S11:** Inference time per protein and peak GPU memory on 64 validation proteins. Time is mean ± SD over the three seeds.

| Batch size | Time (ms/protein) | Peak allocated (MiB) | Peak reserved (MiB) |
|---|---|---|---|
| 1 | 59.28 ±3.54 | 117.4 | 140 |
| 8 | 14.64 ±1.48 | 396.8 | 754 |

